# Genetic differences in microRNA expression plasticity

**DOI:** 10.64898/2026.12.03.771200

**Authors:** Miles Whedbee, Laura Stein, Kim Hoke

## Abstract

This study investigates the divergence of plasticity in microRNA (miRNA) abundances in the brains of Trinidadian guppies from high and low predation environments. We first generated an annotated guppy miRNAome, then categorized the direction and extent of plasticity in individual miRNAs from two populations. We used a 2x2 factorial design, comparing guppies from high- and low-predation populations reared with or without exposure to predator chemical cues. We identified 995 miRNAs, of which 228 (22.9%) aligned with known miRBase sequences. Differential expression analysis revealed 181 (18.2%) miRNAs with population main effects, rearing condition main effects, or population-by-rearing interactions. We observed 81 miRNAs with evolved expression plasticity, with the derived population approximately equally likely to gain, lose, or shift the direction or extent of plasticity compared to the ancestral population. This research provides intriguing evidence that miRNA-based transcriptional regulation might contribute to rapid adaptation and sparks new questions about how divergence in miRNA abundances and resulting mRNA plasticity might shape phenotypic evolution.

## INTRODUCTION

A key objective in integrative biology is to decipher how the intricate interplay between genetic and environmental factors produces layered, interconnected phenotypes, and how these interactions impact evolution (Fischer, Ghalambor, and Hoke 2016). Plasticity shapes variation not only in behavior, morphology, and physiology, but also molecular phenotypes including the gene expression responses that often link environmental influences to outcomes at other levels of biological organization (Renn and Schumer, 2013; Kelly et al. 2012; Moczek et al. 2011; Pigliucci et al. 2006). Recent work has begun to characterize mRNA transcriptional plasticity within an evolutionary context (e.g. Ghalambor et al. 2015; Fischer et al. 2021; Brennan et al, 2022; Wood et al. 2023; Huang et al. 2022), offering a promising avenue to link transcriptional plasticity to phenotypic evolution. We are now poised to identify how divergence in gene expression regulators contributes to the evolution of transcriptional plasticity and the resulting organismal phenotypes.

A number of studies have begun characterizing epigenetic changes that could contribute to evolution of plasticity in mRNA abundance (e.g. Hu and Barrett, 2023; Luo et al. 2025), but the role of miRNA regulation has only been rarely considered (Kelley et al. 2021; Luo et al. 2025; Ren et al. 2025). MicroRNAs (miRNAs) are non-coding small RNA molecules that play a crucial role in regulation of gene expression. MicroRNAs are transcribed from DNA sequences into primary miRNAs, which are then processed into precursor miRNAs and finally mature miRNAs (Ha & Kim 2014). Mature miRNAs frequently interact with the 3′ untranslated region (3′ UTR) of target mRNAs, leading to mRNA degradation or translational repression (Didiano and Hobert 2008). However, interactions between miRNAs and other regions of mRNA, such as the 5′ UTR, coding sequence, and gene promoters, have also been documented (Broughton, Lovci, Huang, Yeo, & Pasquinelli, 2016), and under specific circumstances miRNAs can activate gene expression (Vasudevan, 2012). The interaction between miRNAs and their target genes is dynamic and influenced by various factors, including the subcellular location of miRNAs (Lai, Wolkenhauer, and Vera 2016), the abundance of both miRNAs and target mRNAs, and the strength of miRNA-mRNA interactions (Rykova et al. 2022). Although miRNAs have been implicated in phenotypic evolution, few miRNA investigations have been conducted within a comparative context that allows researchers to characterize how miRNA expression plasticity evolves.

We selected the Trinidadian guppy system in which prior work has demonstrated population differences in mRNA plasticity in the brain (Ghalambor et al. 2015; Fischer et al. 2021; Fischer et al. in press) and extensive characterizations of the evolution of organismal level phenotypic plasticity (e.g. Bashey 2006; Matthews, Reznick, and Dial 2024; Axelrod et al. 2024; Dimitriadou et al. 2023; Yang et al. 2023). Fischer et al. (2021) reared fish from high- and low-predation ancestry in two laboratory environments to distinguish genetic influences (population of origin) from effects of developmental environment (presence or absence of chemical predator cues) on mRNA abundances in the brain. Fischer et al. (2021) demonstrated that differentially expressed mRNAs were approximately equally likely to gain plasticity (evolved plastic), lose plasticity (assimilation), change extent of plasticity (accommodation), and switch the direction of plasticity (reversal) (categories from Renn and Schumer, 2013).

To compare patterns of evolved miRNA plasticity with the previously described mRNA plasticity, we generated an annotated guppy ‘miRNAome’ and categorized the direction and extent of plasticity in individual miRNAs in the brains of fish from two populations of origin. This study aims to document divergence in miRNA expression plasticity in Trinidadian guppies from high and low predation environments, providing insights into how regulatory elements contribute to rapid adaptation and the possibility that miRNA plasticity shapes phenotypic evolution.

**Figure 1:**
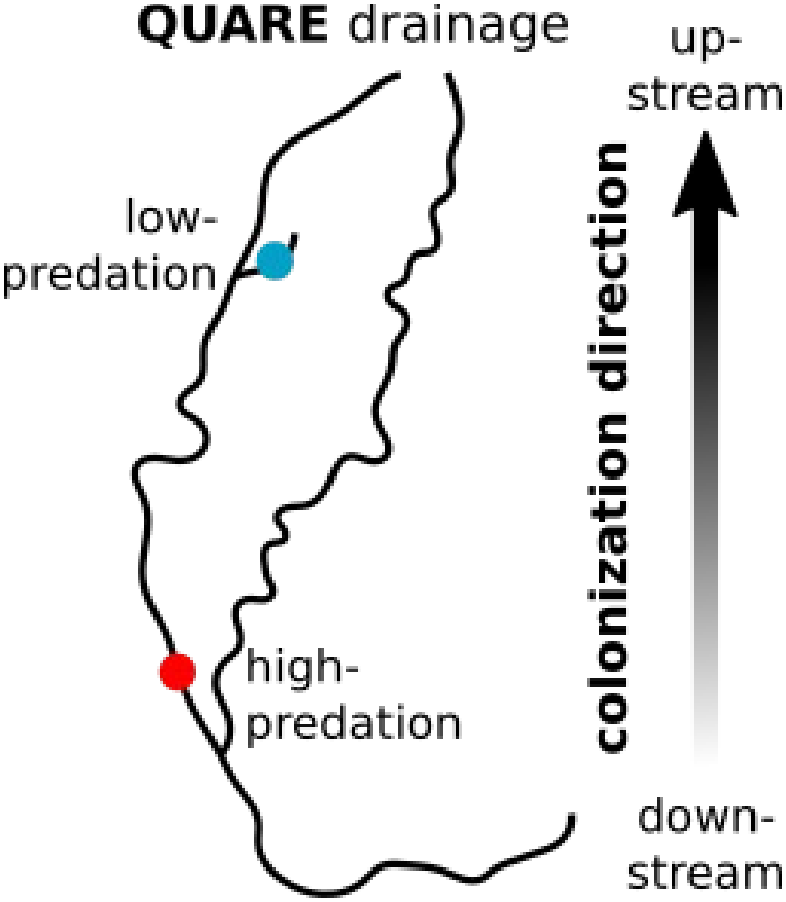
The ancestral high-predation and derived low-predation populations in the Quare drainage. Low-predation guppy populations were established from guppies swimming up waterfalls and colonizing upstream habitats that are absent of their cichlid fish predators. Adapted from (Fischer et al. 2021).

## METHODS

### Husbandry and study design

This study analyzed brain miRNAs from a subset of the same fish previously used to describe behavioral (Fischer et al. 2016) and mRNA (Fischer et al. 2021) divergence and plasticity (fish from high- and low-predation populations within the Quare river drainage; Aripo tissue was not available). The lab collected Trinidadian guppies in 2014 from both high-predation and low-predation localities in the Quare river drainage and established unique families (20-25 family lines for each drainage) in laboratory aquaculture from wild-caught gravid females (Fischer et al., 2016, 2021). The second-generation lab reared fish were established by crossing first-generation lab reared fish with unrelated first-generation fish from the same source population. Siblings from the second-generation matings were split into rearing environments with predator chemical cues (water source tank contained a cichlid predator fed guppies) or without cues (Fischer et al., 2016, 2021; see (Table 1). All experimental methods were approved by the Colorado State University Animal Care and Use Committee (Protocol #12-3818A).

### Tissue collection, RNA extraction, and sRNA library construction

Fish were anesthetized and brains were removed. We flash froze whole brains in liquid nitrogen and homogenized. We extracted total RNA from brain tissue using Qiagen RNeasy Lipid Tissue Mini Kit (Qiagen, Germany) following manufacturer guidelines (E. K. Fischer et al., 2016) and then split samples for mRNA (Fischer et al. 2021) and miRNA characterization. We prepared sRNA libraries using the NEBNext® Multiplex Small RNA Library Prep Set for Illumina® - primer set 1 (New England Biolabs, Massachusetts, USA) following manufacturer instructions. 51 brain libraries were prepared and size selected using BluePippin (Sage Science, MA, USA). We used TapeStation (D1000 ScreenTape, Part no. 5067-5582) to check the distribution of library molecule lengths. We pooled samples with unique barcodes and balanced experimental groups across sequencing lanes. Libraries were sequenced on an Illumina NextSeq500 at Colorado State University.

### Adapter trimming, quality and low complexity filtering

We used bbduk.sh (Decontamination Using Kmers) for adapter trimming and read quality filtering, setting a minimum average read quality cutoff of Phred score 30. The complete command and options used for adapter trimming and quality filtering can be found at (https://doi.org/10.5281/zenodo.8127705). Additionally, we applied low complexity filtering to all reads prior to mapping, employing the low complexity filter tool from the PRINSEQ package with the lc_method set to ‘DUST’ and lc_threshold set to 32.

### Reads mapping and miRNA discovery using mirdeep2

The miRDeep2 package (Friedländer, MacKowiak, Li, Chen, & Rajewsky, 2012) was used for discovery of novel and conserved miRNAs in our guppy sRNA sequencing data. We ran the (mapper.pl) script for reads preprocessing and mapping to the most recent guppy reference genome (GCA_904066995.1) (see <u>supplemental file1</u> for summary statistics of mapping). Pre-processing collapsed reads into read groups and size-selected for sequences 18-34 nt, then miRDeep2 detected miRNAs in each tissue using Bayesian statistics to score the “fit” of sequenced small RNAs to a biological model of miRNA biogenesis (miRDeep2_core_algorithm.pl; Friedlander et al. 2012).

### Putative miRNA precursors assessment

We assessed the putative miRNA precursors (pre-miRNA) for confidence of the prediction (https://doi.org/10.5281/zenodo.8127717 for a complete list of all the putative pre-miRNAs, N = 2883 all tissues). We used the quantifier.pl module from miRDEEP2 to generate a counts matrix of both mature and star sequences. Inspecting pre-miRNA, mature, and star sequence alignments showed that some of the lower read count signatures likely represented true miRNAs based on miRNA and miRNA* read alignment and exact matches in miRBase. To maximize miRNA discovery rate, we used a cutoff of 3 mature reads mapped per million (RPM) for post-filtering to finalize our read set. We also required independent calls of the mature sequence in at least 10 samples. From the total set we retained 995 miRNA signatures for differential expression analyses (see https://doi.org/10.5281/zenodo.8132659 for read counts, mature sequences). We did not use mirdeep2 score in post-filtering to avoid removal of putative miRNAs with strong alignment support.

### Differential expression analysis

We performed a differential expression (DE) analysis on our miRNA data set. We wrote a custom R script for statistical modeling of differences in expression across population, rearing condition, and the interaction of the two. To test for miRNA differential expression, we used a generalized linear mixed model (GLMM), and family was included as a random variable. The R function glmer.nb() from the package lme4 Bates D, Mächler M, Bolker B, Walker S (2015) was used as the base function in the script, which uses a negative binomial probability function. Model estimates and p-values for population, rearing, and interaction effects (as well as simple contrasts) were calculated from the test() and lsmeans() functions with formula, ∼Pop:Rearing. We calculated FDR adjusted p-values for population, rearing, and interaction effects using the R package ‘fdrtool’ and the fdrtool() function with the default cutoff method set to default ‘fndr’. We considered any effects with FDR ≤ 0.05 to be significant.

### Categorization of evolved patterns of plasticity

As per Renn and Schumer (2013) the ‘patterns of evolved plasticity’ in gene expression can be characterized using four categories of reaction norms, *assimilated*, *accommodated*, *evolved plastic*, and *reversed.* We assessed patterns of plasticity based on evaluating post-hoc simple effects only after finding evidence for an interaction effect between population of origin and rearing environment. We used the following technical definitions to categorize reaction norms for those miRNAs with statistically significant interaction effects (false discovery rate < 0.05): *Accommodation* refers to simple effects demonstrating plasticity in the same direction in both ancestral high-predation and derived low-predation populations, such that the interaction effect indicated quantitative differences. The *assimilation* pattern reflects a simple effect demonstrating ancestral plasticity that is not detected in the derived population. E*volved plastic* indicated the ancestral population exhibited no plasticity, and the derived population did exhibit plasticity. Lastly, *reversed* indicated plasticity was observed in both populations, but the directions of plasticity were opposite.

## RESULTS

### miRNA sequence orthology and clustering

We assessed miRNA sequence similarity to a custom BLAST database composed of all miRBase mature sequences. Of the 995 miRNAs, 228 (22.9%) aligned with the miRBase custom database with no more than one mismatch. The 228 matched miRNAs were derived from 184 pre-miRNAs. This set of 228 miRNAs, due to the combination of individual sequence analysis, and orthologous matching is considered our highest confidence predictions. The 228 matches were assigned to a total of 75 miRNA families based on the seed sequence (bases 2-7 from the 5’ end of the miRNA), and at most a single nucleotide mismatch was allowed within the seed sequence (Table 2).

**Table 2:**
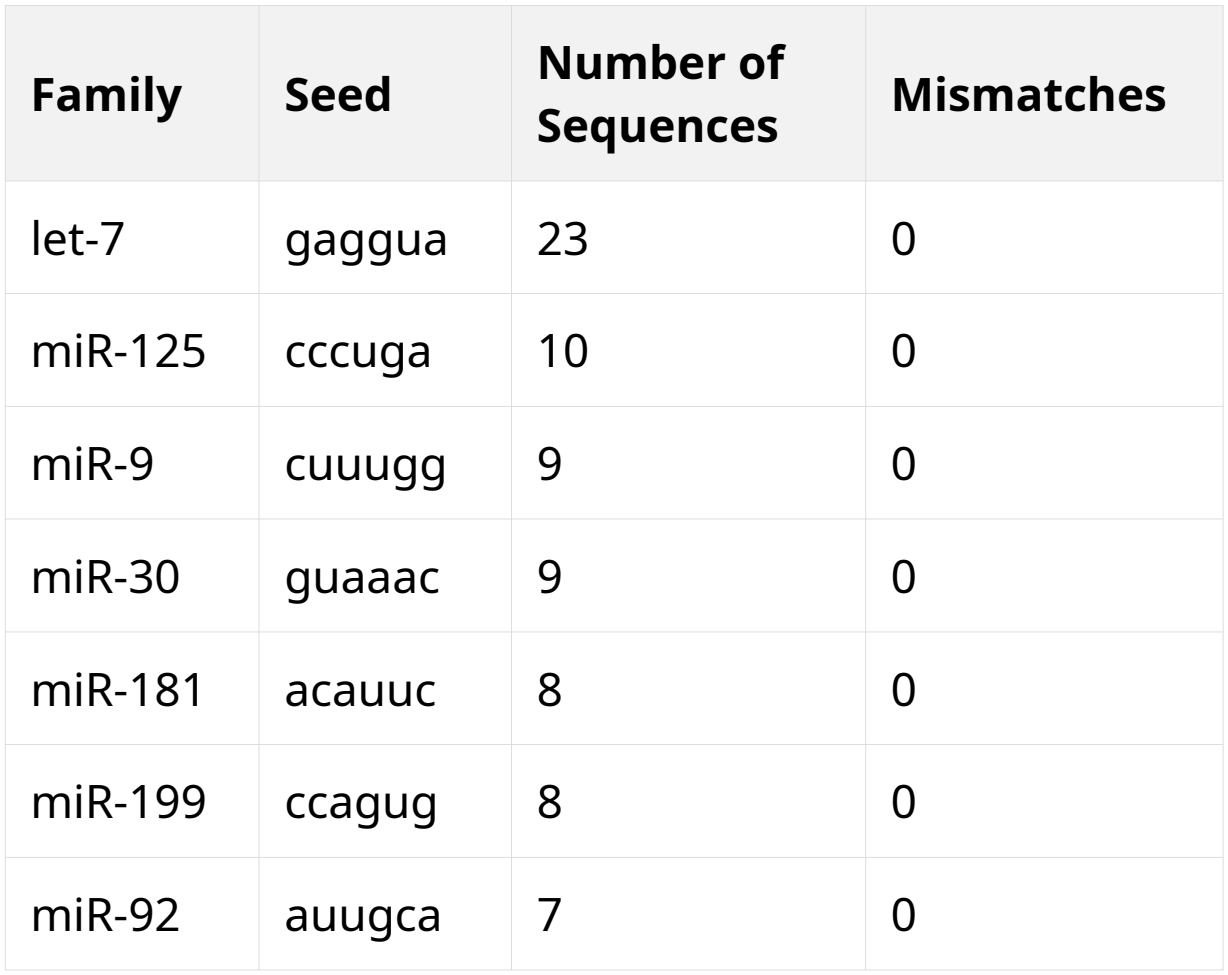
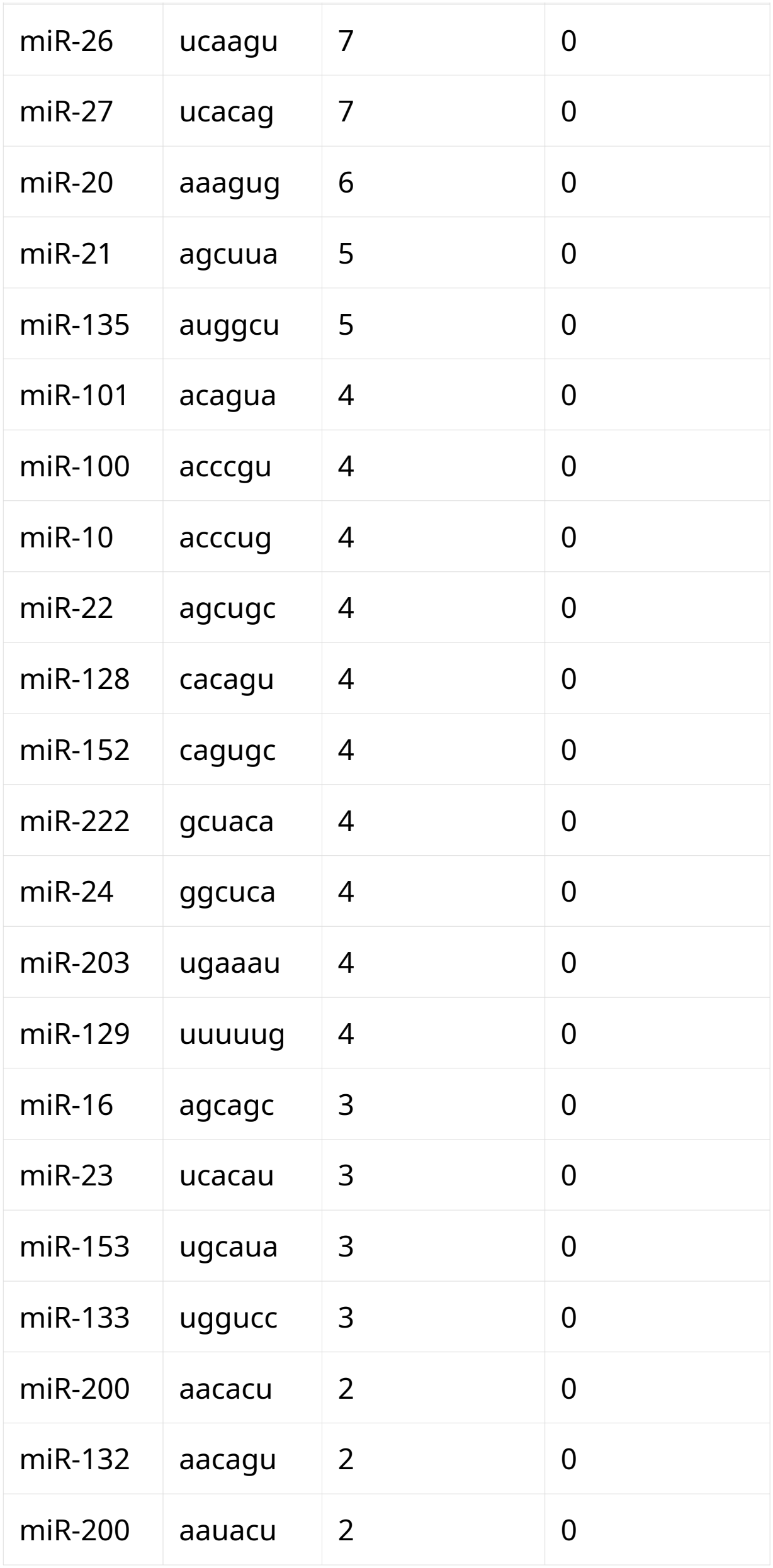
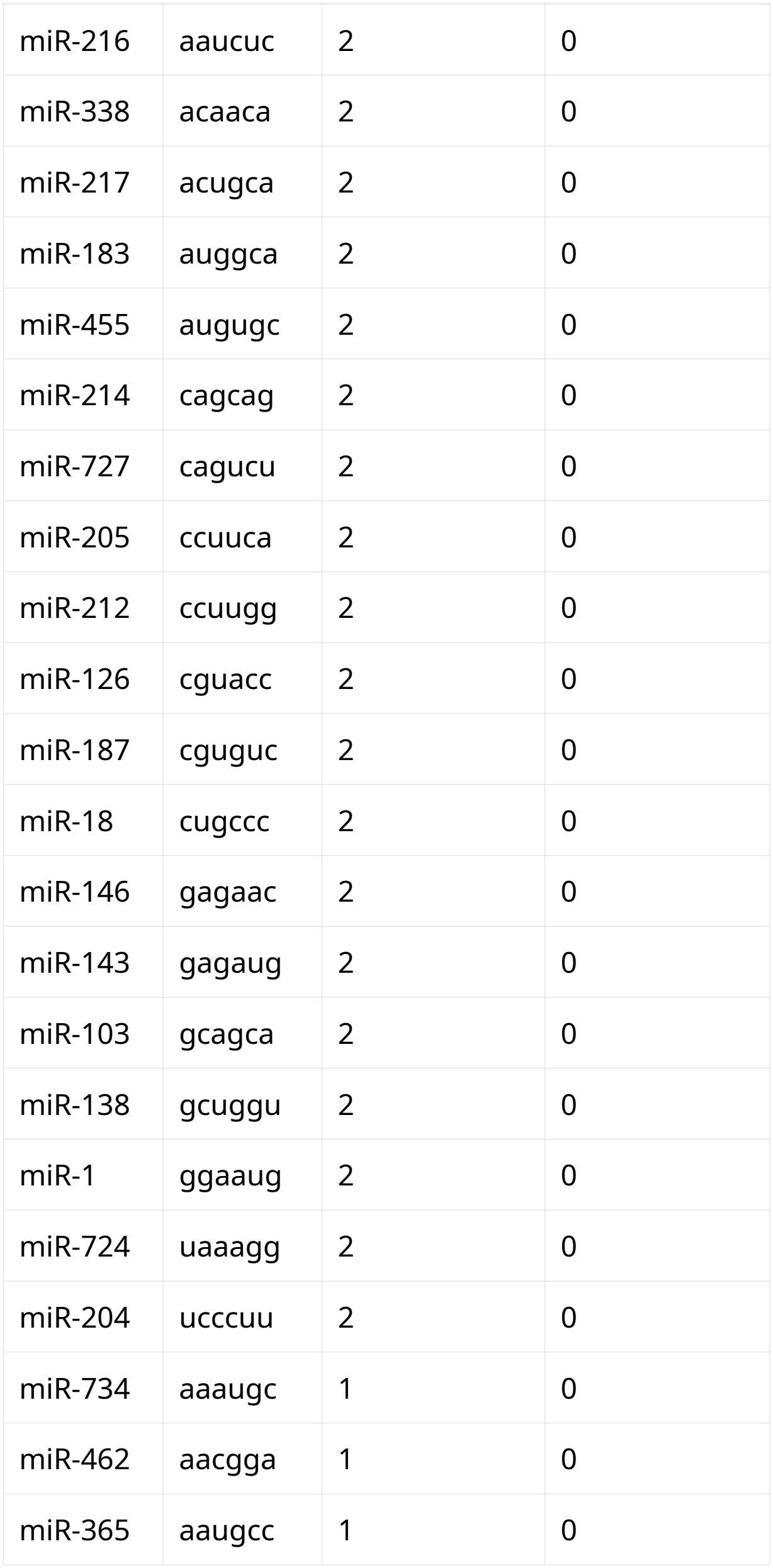
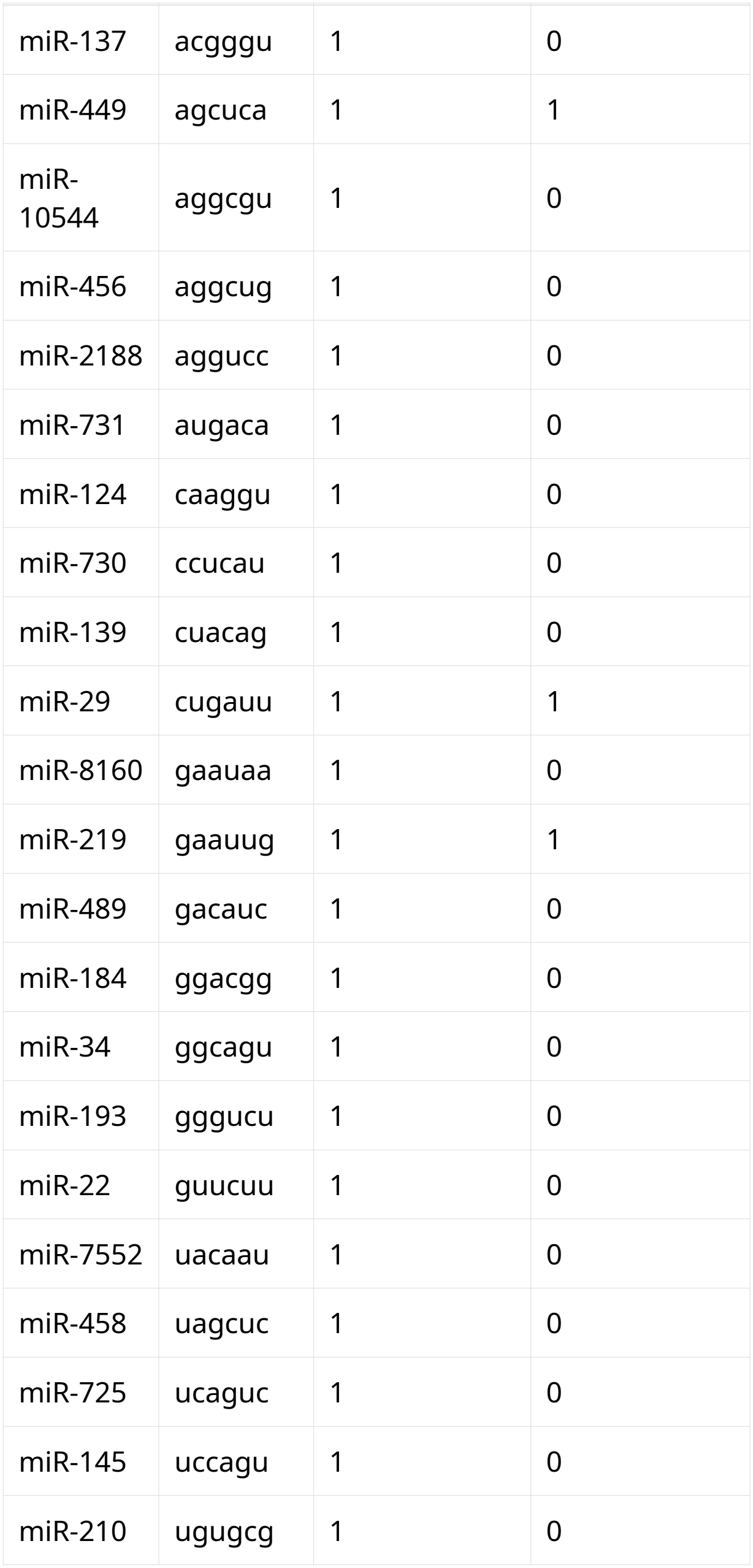
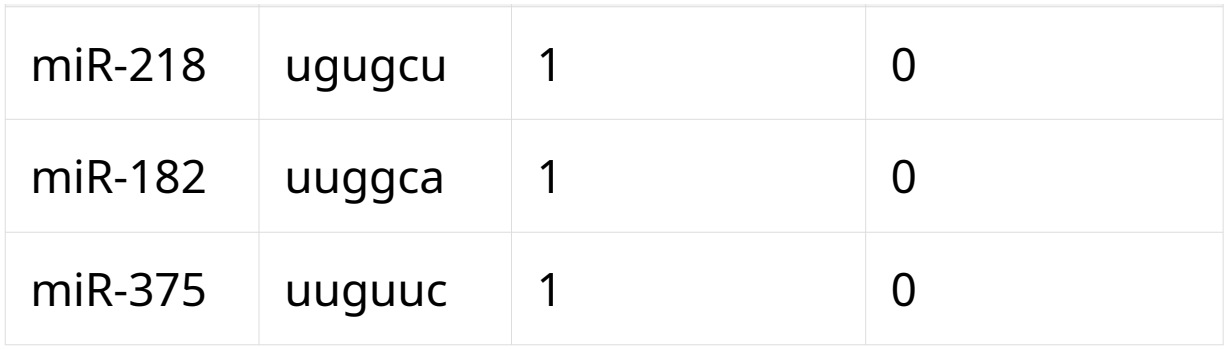
Table of miRNA families for discovered miRNAs, including numbers of miRNA sequences with a given seed sequence.. All nucleotide mismatches were in non-seed sequence.

### Differential expression analysis

We analyzed the larger set of 995, of which we are confident in the miRNA predictions primarily from the structural analysis. We showed a total of 181 (18.2% of the 995 total miRNAs analyzed) differentially expressed miRNAs including main effects of population of origin, rearing condition, as well as population-by-rearing interactions (Fig. 1).

**Figure 1:**
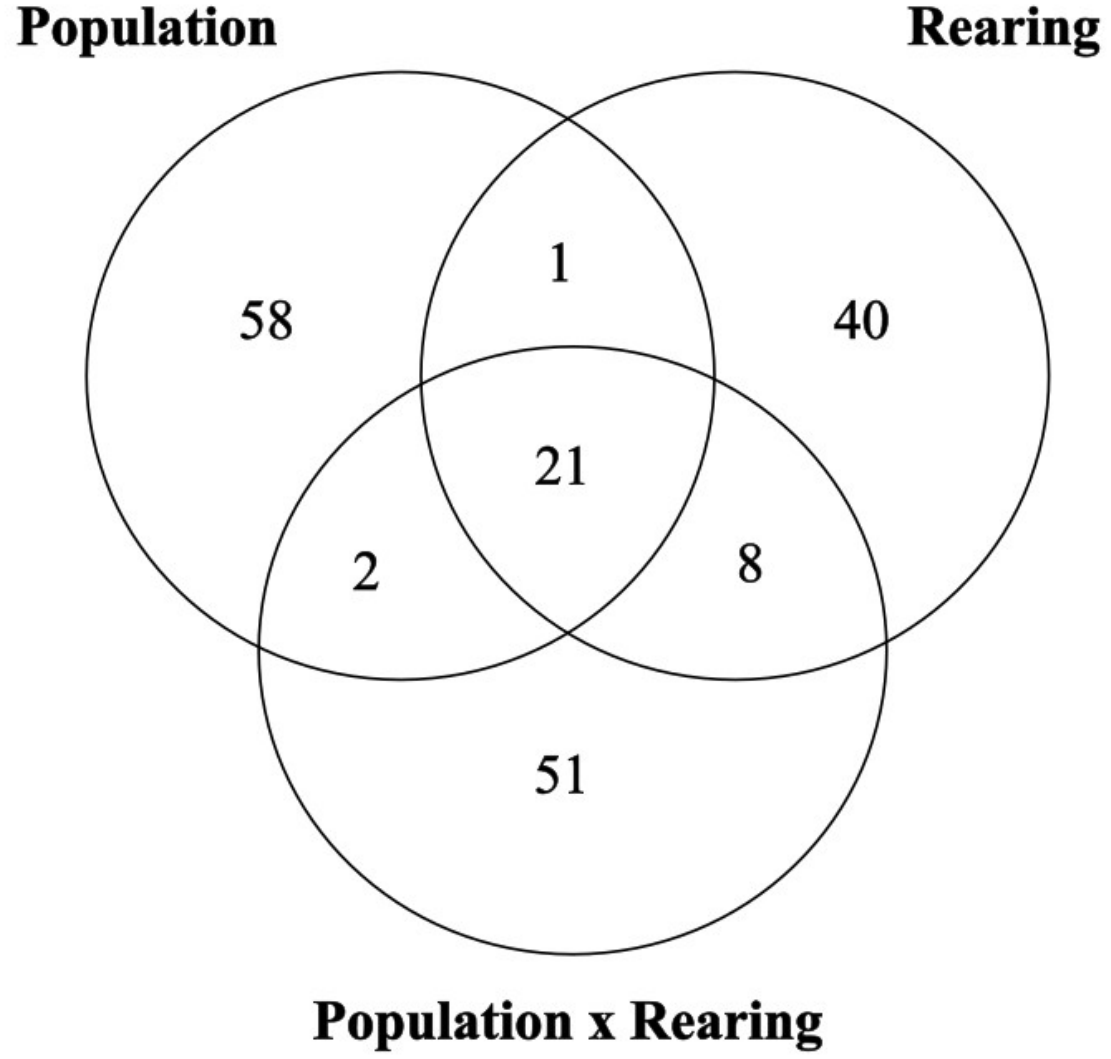
Overview of miRNA differential expression results. Interaction effects were the most common (N = 81, 45.3%), followed by population main effects (N = 59 excluding those with interaction effects, 32.0% of DE miRNAs), and rearing effects (N = 41 excluding those with interaction effects, 28.2%).

### Population main effects

The high predation population (Quare) had 31 miRNAs with higher expression compared to the low predation population (Campo), and 28 had higher levels in high predation as compared to low predation (excluding miRNA transcripts with statistically significant interaction effects). Population DE miRNAs were mainly distributed in the mid- and lower expression level, i.e. log10 mean expression levels ranging from −1.14, 1.67 (Fig. 2).

**Figure 2:**
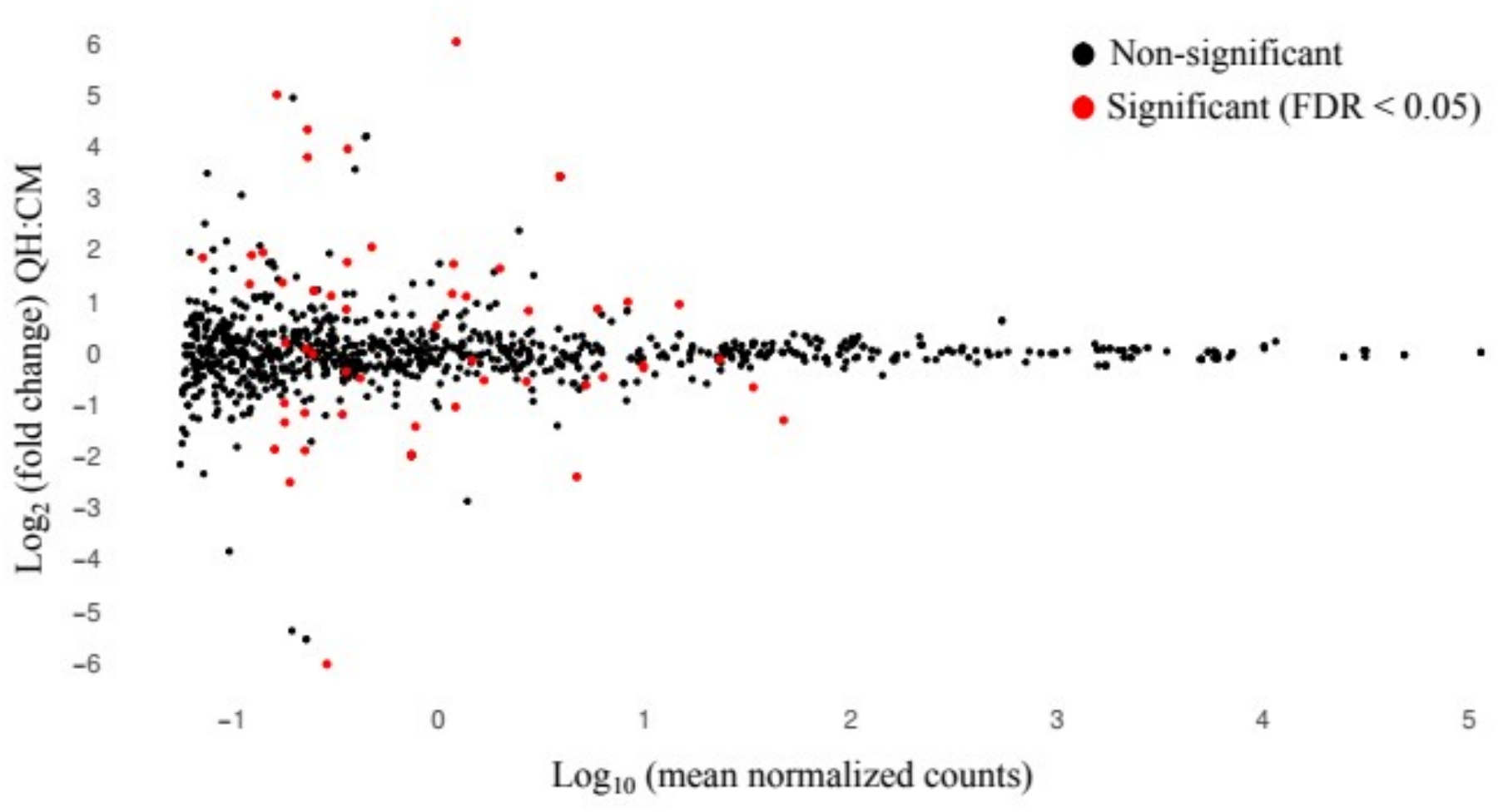
No population effect, population of origin (FDR < 0.05). Differentially expressed miRNAs were equally likely to be up- and down-regulated in the two populations, with differential expression detected in miRNAs with low to moderate abundances. The Y-axis is the difference in expression as Log2(fold change) high-predation : low-predation. The X-axis is the Log10 of the mean normalized counts. N = 59 DE miRNAs, FDR < 0.05.

### Rearing condition main effects

Rearing condition influenced abundances of 41 miRNAs ( FDR < 0.05, after intersecting interaction effects were removed; Fig. 3).

**Figure 3:**
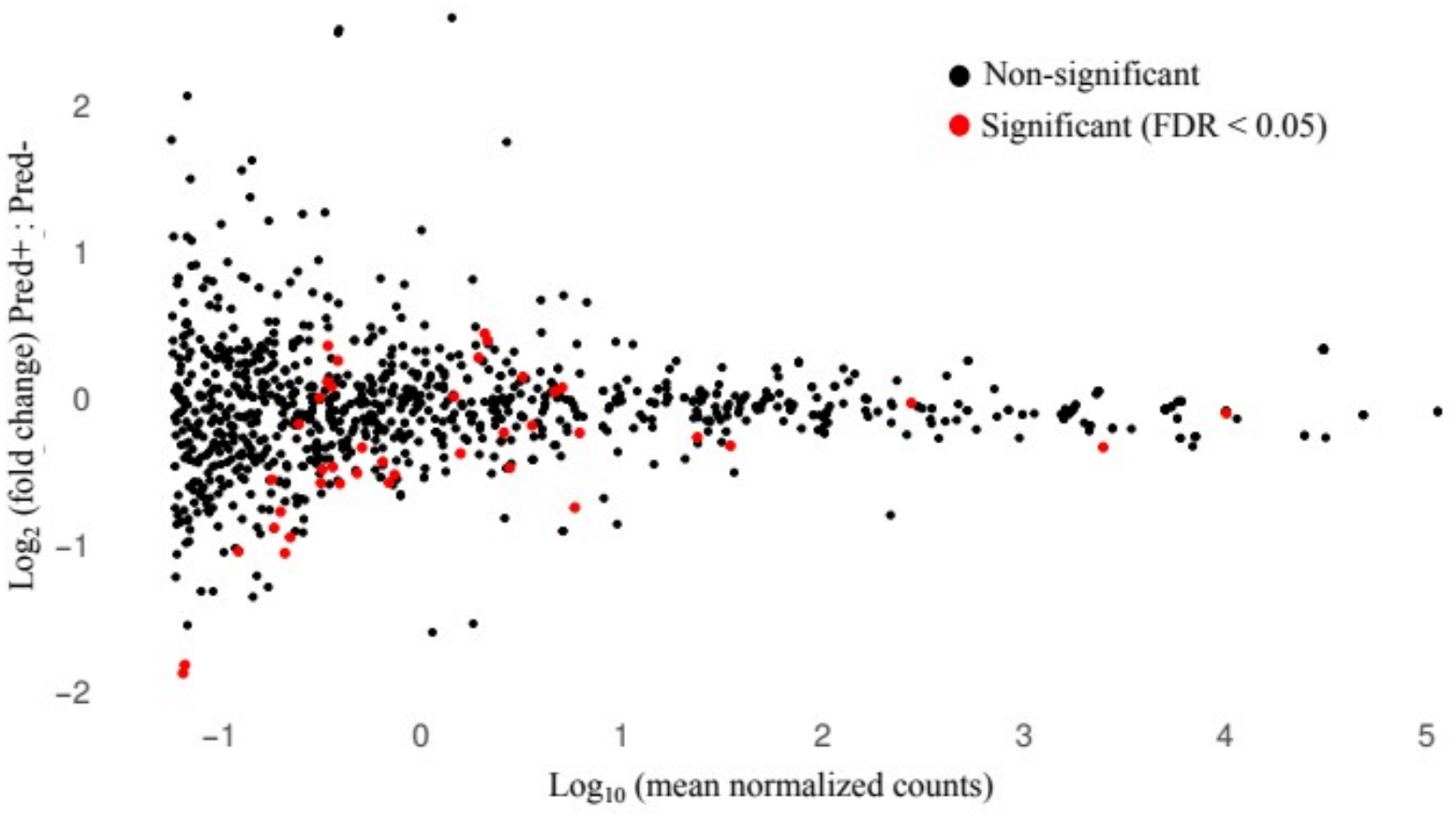
Differentially expressed genes appear biased towards up-regulation in the rearing condition in which predator cues were absent. miRNAs with differential expression were observed from low to high abundances. The Y-axis is the difference in expression as Log2(fold change) predator cue present : predator cue absent. The X-axis is the Log10 of the mean normalized counts. N = 41 DE miRNAs (FDR < 0.05).

### Evolution of miRNA expression plasticity

We detected 81 miRNAs in which the populations differed in expression plasticity, i.e. miRNAs with significant population-by-rearing interaction effects (FDR < 0.05). To characterize the patterns of evolved plasticity, we classified all but 1 interaction effects into one of four reaction norm categories (Fig. 4). All four categories were represented fairly evenly. *Reversed* (plasticity in both populations, in opposite directions) and *evolved plastic* (no plasticity in ancestral, plasticity in derived) were the largest categories (N = 24, 29%), and (N = 23, 28%), followed by *assimilated* (ancestral plasticity, no derived plasticity) (N = 21, 26%), and *accommodated* (change in magnitude of plasticity between ancestral and derived) (N = 13, 14%) (Fig. 4).

**Figure 4:**
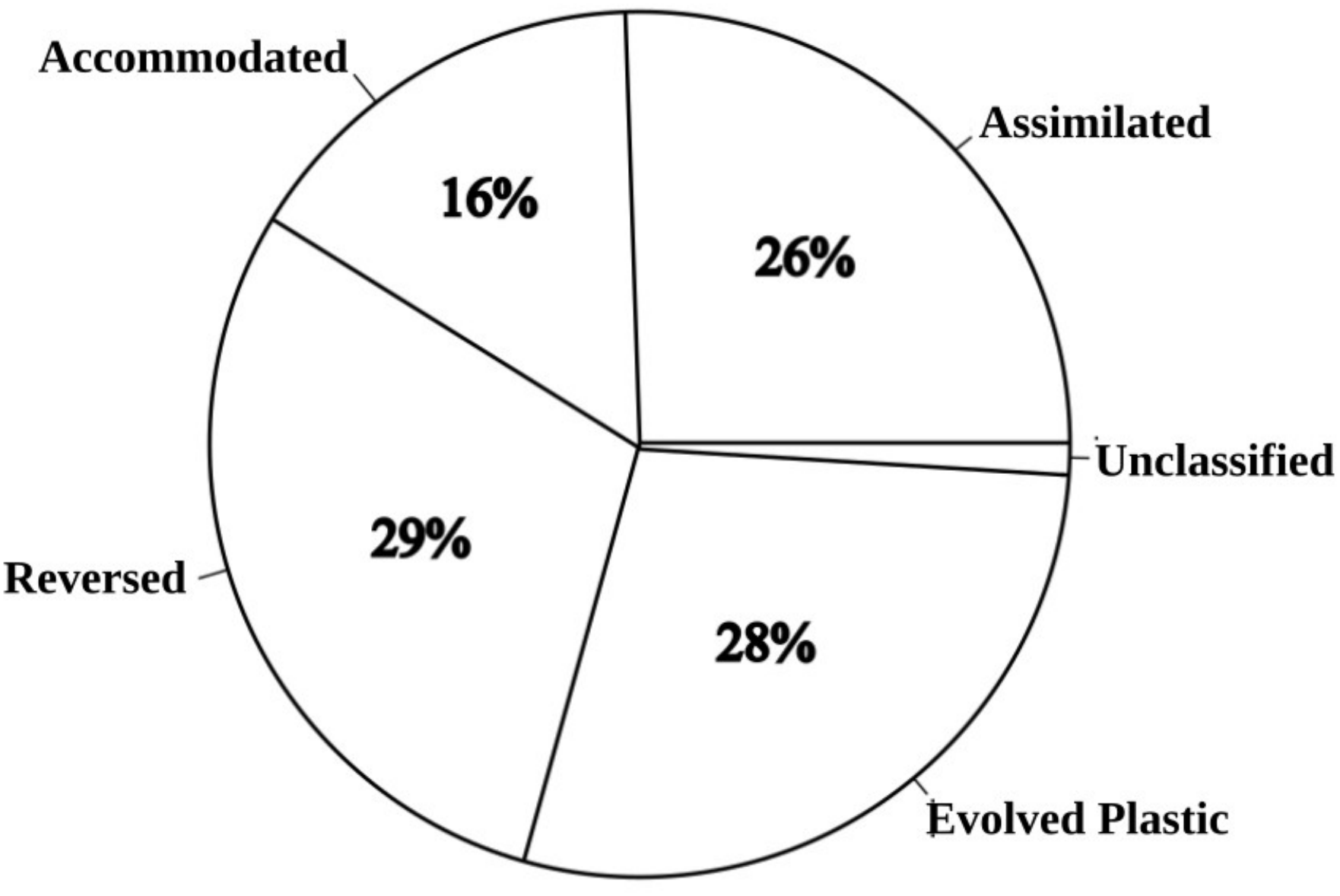
Percentages of each DE population-by-rearing miRNAs (N = 81) within the four proposed categories of evolved plasticity. These categories are based on simple effects with FDR less than 0.05.

## DISCUSSION

MicroRNA-mediated regulation plays a crucial role in the complex network of gene expression control (Seida et al. 2025, Kittelmann et al. 2018; Kang and Hata 2012; Citrin, Fernández-Hernando, and Suárez 2021; Morgan and Bale 2012). Unraveling the intricacies of this regulatory mechanism is essential for devising a more comprehensive understanding of the molecular pathways that drive phenotypic evolution across species. We identified 181 differentially expressed miRNAs, representing 18.2% of the total miRNAs analyzed. This high proportion suggests that miRNAs may play a substantial role in the guppy’s response to varying predation pressures (Fig. 1). The prevalence of population effects, rearing condition effects, and their interactions highlights the complex nature of miRNA regulation in response to environmental changes.

We detected 59 miRNAs with significant population main effects in fish reared in the lab for two generations, likely a consequence of genetic differences between high-predation and low-predation populations (Fig 2). This finding demonstrates that miRNA abundances evolve as populations colonize and adapt to different predation regimes. The relatively equal distribution of up- and down-regulated miRNAs is consistent with population differentiation that includes both the enhancement and suppression of specific miRNA-mediated regulatory pathways that could alter mRNA transcript abundances and co-expression patterns (Fischer et al. 2021, 2025). In addition, some of this divergence in miRNA abundances could reflect evolution of cellular composition; any miRNAs highly enriched in restricted cell populations could increase or decrease in whole brain abundance if those restricted cell populations changed prevalence within the brain. Our findings complement prior work indicating lineage differences in miRNA abundances in several tissues of closely related fish populations (e.g. Nascimiento Oliveria, Kelley, Luo et al. 2025) by adding to growing evidence that miRNA abundances diverge at similar rates as mRNA abundances (Luo et al. 2025), and we extend this work by demonstrating that population or ecotype differences in tissue-specific miRNA abundances persist in animals reared in the lab for two generations to minimize environmental influences.

We observed 41 miRNAs with main effects of rearing condition, demonstrating that miRNA expression in guppy brains is responsive to the presence or absence of predator chemical cues throughout development (Fig. 3). This developmental plasticity in miRNA expression could contribute to mRNA plasticity (characterized in Fischer et al. 2021, 2025) and hence the guppy’s ability to adjust its phenotype in response to environmental indicators of predation risk. Due to continuous lifetime exposure to predator chemical cues, we cannot distinguish acute and developmental effects on miRNA abundances in this study. Prior work has demonstrated plasticity in miRNA abundances following exposure to other environmental conditions, e.g. salinity challenges influence gill miRNA abundances (Huang et al. 2021), yet we generally lack information on the dynamics of miRNA changes when organisms face environmental stressors. Future work is needed to parse the extent to which miRNAs might commonly be rapid ways animals tune mRNA abundances within cells as opposed to reflecting slower developmental changes.

We detected 81 miRNAs exhibiting evolved expression plasticity, as evidenced by statistically significant population-by-rearing interaction effects (Fig. 4). The classification of these miRNAs into four categories of evolved plasticity patterns demonstrates that populations were approximately equally likely to gain, lose, or shift the directions or extent of plasticity in miRNA abundances in response to predator chemical cues (Fig. 4). The observed patterns of evolved miRNA plasticity align with previous findings on mRNA plasticity in guppies (Fischer et al. 2021). This parallel evolution of plasticity at both the miRNA and mRNA levels is consistent with either changes in cell composition as above, or with a coordinated response of the gene regulatory networks to environmental changes across developmental and evolutionary time scales. Transcriptomic analyses with single cell resolution and rapidly advancing analyses to estimate gene regulatory networks within cells offers great hope to link genetic differences between populations to the abundance of specific regulatory miRNAs and downstream mRNA targets, as well as the experience-dependent and evolutionary shifts in mRNA coexpression (Fischer et al. 2025).

Limited prior work has assessed population or ecotype differences in miRNA plasticity, and these studies described surprisingly low levels of evolved miRNA expression plasticity even in response to major physiological challenges such as acute temperature stress (Graham and Barreto. 2019) or osmotic challenge (Rastorguev et al. 2017). Direct comparisons are hampered by the relatively low sample sizes of prior studies and the use of wild-caught animals with uncontrolled developmental exposure to relevant environmental stressors, as well as differences in analytical approaches. Thus, future work comparing timescales of exposure to environmental stressors in a wide range of taxa is required to devise general principles about the extent to which acute or developmental plasticity in miRNA abundance is more likely to diverge. With those caveats in mind, we propose that the diversity of plasticity patterns observed in miRNAs may contribute to the guppy’s remarkable ability to rapidly adapt to new predation regimes (Rosenthal et al. 2021; Whiting et al. 2022) and highlight the importance of considering miRNA regulation more commonly in studies of phenotypic evolution..

## DATA ACCESS

The raw sequence files (Fastq) can be found at the following sequence read archive: https://www.ncbi.nlm.nih.gov/sra/PRJNA1070007

## ACKNOWLEDGMENTS

We extend our gratitude to the Colorado State University Guppy Group for their assistance with fish care, particularly to Sarah E. Westrick and Kimberly E. Dolphin for their contributions to tissue collection. We are especially thankful to Tai Montgomery and his research group for their pivotal role in helping to generate the small RNA libraries and conducting the miRNA analyses.

